# OPHELIA: a grounded agentic framework for proteomics metadata extraction

**DOI:** 10.64898/2026.12.18.774841

**Authors:** Harikrishnan Ramadasan, Fatemeh Mirzadeh Sarcheshmeh, Ian Sitarik, Katerina Nastou, Arnaud Jung, Sander Heyndrickx, Eric W. Deutsch, Samuel de la Cámara-Fuentes, Karolina Krystofova, Lev I. Levitsky, Marta Lozano-Prieto, Ana Mendes, Magnus Palmblad, Tobias Schmidt, Veit Schwämmle, Armin Soleymaniniya, Natalia Tichshenko, Julian Uszkoreit, Tim Van Den Bossche, Maike Weber, Iddo Friedberg, Shomir Wilson, Lennart Martens, Wout Bittremieux, Tine Claeys

## Abstract

Public proteomics repositories contain tens of thousands of datasets whose reuse depends on experimental context that is often missing from structured metadata and is only described in the associated paper. Manual curation does not scale, while automated extraction with large language models (LLMs) can produce plausible but unsupported annotations if not grounded. Here, we present OPHELIA (Ontology-grounded Proteomics metadata Harvesting with Evidence-Linked Information Agents), an agentic text-mining framework that reconstructs the biological, technical, and experimental context of deposited datasets from text. Three specialized agents populate a fixed schema of 38 fields, linking each extracted value to its supporting evidence span and normalizing it against community ontologies. We benchmarked OPHELIA against human annotations, establishing an empirical reference for curation performance. A cumulative ablation analysis shows that specialization, rule-based checks, and normalization matter more for accuracy than the underlying LLM. Across six models, open-weight and commercial systems performed comparably. Applying OPHELIA to 1,736 PRIDE datasets and their associated papers, we quantify the complementarity between repository record and paper, finding that repository descriptors partially compensate for inaccessible full texts, particularly for technical annotations. Finally, an independent LLM judge, which evaluates every value against the source text, finds that our extractions are supported to a degree comparable to those in manually curated metadata files. We release OPHELIA as an open-source tool to enable both retrospective metadata recovery from existing datasets and automated annotation during deposition.

## Introduction

The systematic sharing of biological data has become a central mechanism by which life sciences accumulate and extend knowledge, guided by the FAIR principles^1^. This has led to an accumulation of large volumes of genomics, transcriptomics, proteomics, metabolomics, structural, and imaging data in various public repositories^2–5^. However, the potential scientific value of these deposited datasets hinges on the presence of sufficient context for interpretation and reuse^6–8^. That context is captured in metadata: the organism, tissue, cell type, disease state, perturbation, replicate structure, instrument, and processing choices behind a measurement. Consequently, datasets that are technically accessible but lack metadata in a structured form remain difficult to interpret and reuse. The cost of incomplete metadata is increasing as datasets are reused for purposes beyond those originally envisaged by their depositors, including cross-study meta-analysis, benchmarking of computational methods, and the training of machine learning models^9–12^. In each of these settings, incomplete or missing metadata translates directly into issues such as inappropriate dataset selection, confounded comparisons, and ultimately an inability to reach meaningful biological conclusions.

Mass spectrometry-based proteomics shows both the promise and the difficulty of such structured reuse of public data. Proteomics repositories coordinated through ProteomeXchange^4^ contain large numbers of datasets combining raw instrument files, processed identifications, and links to associated publications, and have already successfully supported repository-scale reanalysis, comparison of protein abundances across conditions, the evaluation of identification and quantification workflows, and the development of spectral prediction and *de novo* sequencing models^13–18^. However, more advanced reuse, particularly with a biological goal, requires more detailed annotations, including organism, tissue, cell type, disease state, sample preparation, digestion enzyme, labeling strategy, enrichment protocol, acquisition mode, instrument, fractionation scheme, and replicate structure. The majority of these annotations are absent from structured repository fields, inconsistently represented across submissions, or stated only in free text or the associated paper^7^. Biology-oriented reuse is therefore in practice bounded by the ability to read and correctly interpret scientific text at scale.

Community standards address part of this problem. SDRF-Proteomics^19^ represents the relationships among samples, assays, raw files, and experimental variables in a structured tabular format, and annotation tools now support standard-compliant submission of this information^7,20^. However, adoption of SDRF remains limited as only a fraction of public proteomics datasets is associated with SDRF metadata upon submission. More fundamentally, existing SDRF-annotation tools^7,21^ are routinely used for new depositions but only rarely for recovery of existing records. Indeed, many valuable datasets predate SDRF, and recent submissions are often incompletely annotated, leaving metadata essential for reuse described only in the associated paper, and often insufficiently^7^. This in turn forces researchers who wish to reuse public proteomics data to read these papers by hand before deciding whether a dataset suits their analysis, a slow and error-prone process. An obvious solution lies in the automated reading of biomedical literature, which has already been actively pursued for many years. Dictionary-driven entity recognition is the established approach, and is utilized at scale in systems such as SciBite^22^ and Europe PMC^23^. However, while these systems recognize entities, they lack context awareness, which limits utility (e.g., errors such as the programming language Python being annotated as a species). Large language models (LLMs) remove this constraint, and the closest prior work here is SPIRES^24^, which takes a user-defined schema, queries a model recursively over nested structure, and grounds each extracted value to an ontology identifier. However, SPIRES extracts general nested relations from a single input text and does not treat a specific deposited dataset as the object of extraction, with no mechanism for reconciling what a manuscript states against what an associated repository record states. Nor does SPIRES distinguish a reliable extraction from an unreliable one: once a value resolves to an ontology identifier, the tool has no further way to flag it for downstream review. Moreover, it is not known whether SPIRES’s accuracy depends on the specific model behind it, as the published evaluation used a single commercial model. This raises the question of whether a community resource of dataset metadata should depend on a commercial model, and whether it will still be reproducible years later^25,26^.

More recently, agentic systems built on LLMs have been applied to the curation of sample metadata in transcriptomics. Multi-agent workflows curate sample-level metadata of studies in the Gene Expression Omnibus (GEO) and normalize the extracted terms to ontologies through embedding-based retrieval^27,28^. These studies show that LLM-based extraction with ontology normalization is feasible at scale. However, they target transcriptomics, where sample records are deposited in a common repository structure. To our knowledge, no comparable system exists for proteomics, where sample-level context is largely absent from the repository record and has to be reconstructed from the associated manuscript.

Here we present OPHELIA (Ontology-grounded Proteomics metadata Harvesting with Evidence-Linked Information Agents), an agentic text-mining framework that reconstructs the biological, technical and experimental context of public proteomics datasets from their associated manuscripts. OPHELIA decomposes metadata extraction across specialized agents operating on a fixed schema of 38 fields. Each extracted value is linked to its supporting sentence and normalized to community ontologies.

We evaluate OPHELIA at several levels. First, we establish a human-performance reference using 27 manuscripts annotated by nine human experts. Second, a cumulative ablation analysis quantifies the contribution of individual OPHELIA components. Third, we benchmark six different models, showing that open-weight models can perform comparably to commercial alternatives and that effective metadata extraction need not depend on a proprietary language model. Fourth, we introduce an independent LLM-based evaluation of textual evidence that shows that our annotations and manual SDRF-Proteomics annotations are comparably supported. Finally, we apply OPHELIA to 1,736 PRIDE^29^ datasets and their associated publications, quantifying the complementary information contained in structured repository records and scientific manuscripts, including the extent to which repository metadata can compensate for inaccessible full texts.

## Results

This study uses three datasets, described in detail in the Methods. First, 27 open-access manuscripts annotated by nine experts after multiple annotation rounds. This set quantifies variability of human annotation (Fig. 1). Second, 137 PRIDE datasets with manually curated SDRF-Proteomics annotations split into training and test datasets for prompt development, ablation and model comparison (Fig. 3) and evaluation by an LLM judge (Fig. 4). Third, OPHELIA was applied to 1,736 human PRIDE datasets to compare content of manuscript and dataset descriptors (Fig. 5).

**Figure 1.**
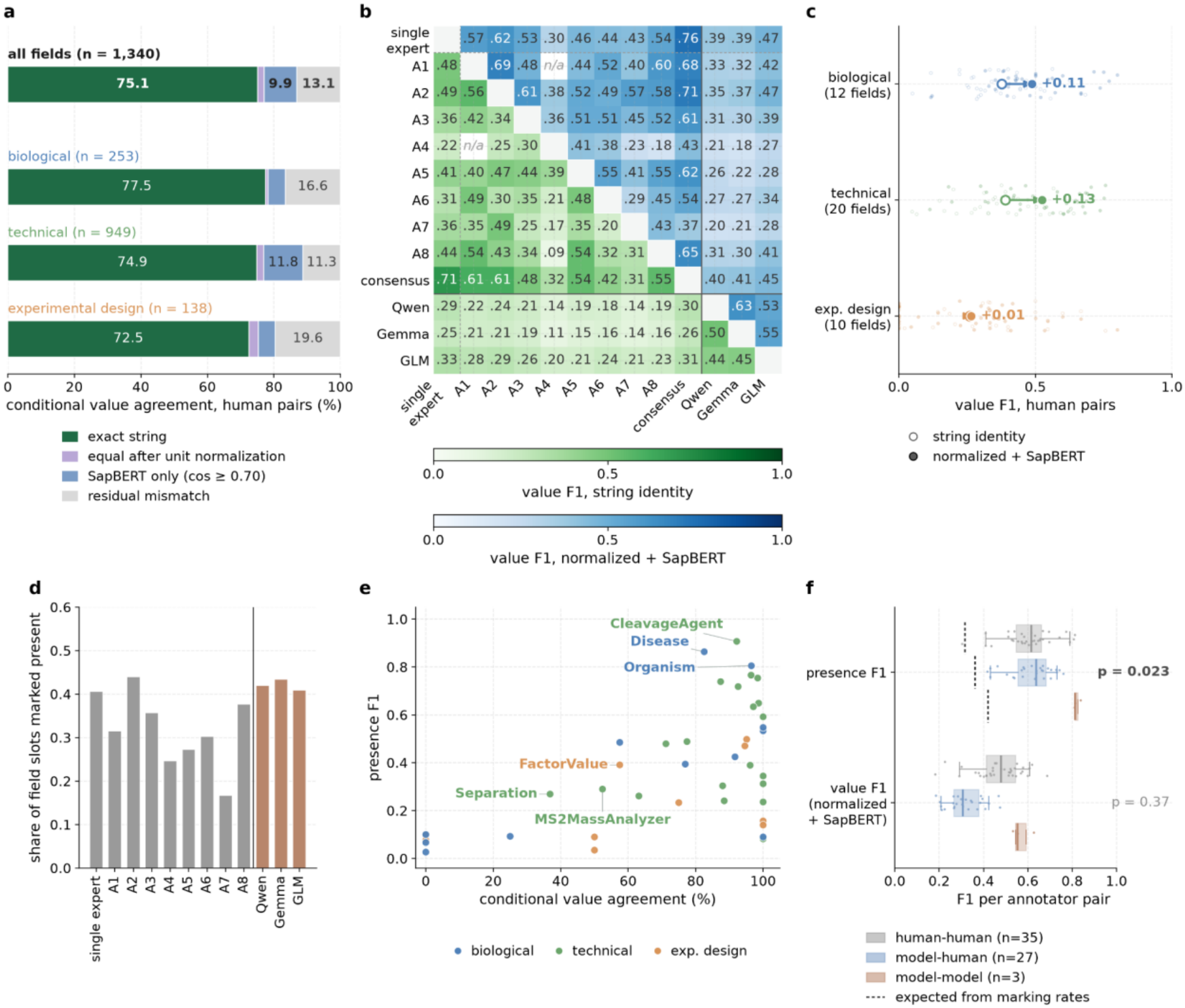
Expert annotators agree only partially on proteomics metadata, and three models agree with each other more than with the experts on which fields are stated. The data cover 27 manuscripts and 42 fields. Nine human annotators took part (one expert on all papers, A1-A8 on overlapping batches), together with the harmonized consensus and three models (Qwen3.8-27B, Gemma 4 31B, GLM-4.7 32B). Human pairs exclude the consensus. Presence F1 scores whether both annotators tagged a field in a paper. Value F1 scores whether they gave the same values. Conditional value agreement is the share of instances tagged by both annotators in which the values match. (a) Conditional value agreement between human pairs (n = 1,340 both-tagged instances), split by match type: identical strings, equal after unit normalization (numeric fields), matched only by SapBERT (cosine ≥ 0.70; text fields), or unmatched. Unlabelled segments: unit normalization 0.8-2.9%, SapBERT 5.1%. (b) Pairwise value F1 for every identity. Lower triangle, identical strings. Upper triangle, normalized + SapBERT (unit-normalized numbers and SapBERT cosine ≥ 0.70). n/a, no shared papers. (c) Value F1 between human pairs per category, string identity (open) and normalized + SapBERT (filled). Large markers, means; small points, pairs. (d) Share of document × field slots each rater marked present. Gray, humans; brown, models. (e) Presence F1 per field (mean over human pairs) against conditional value agreement per field (normalized + SapBERT, as in a). Open markers, fields with fewer than 10 both-tagged instances. (f) Presence F1 and value F1 (normalized + SapBERT) per pair, grouped as human-human (n = 35), model-human (27) and model-model (3). Dashed lines, presence F1 expected from the raters’ marking rates alone (d). p, rater-level permutation test, model–model against human–human.

### Language models agree more consistently than human experts

To assess performance of agentic metadata extraction, we first established a human baseline. By having a team of experts curate manuscripts, we provided a reference of human variability in manual annotation and examined sources of disagreement. A core group of annotators first established annotation rules across three annotation cycles followed by selection of 27 open-access proteomics manuscripts based on two criteria: (i) an available annotated SDRF-Proteomics file to confirm that annotation was feasible, and (ii) a mix of journals and publication years to mitigate potential bias. Nine experts annotated these manuscripts using only the abstract and materials and methods at the 2025 EuBIC-MS developers’ meeting^30^, eight working through overlapping batches and one covering the full corpus alone. A harmonized consensus was reconciled from their output. Forty-two entity types were annotated often enough to support pairwise comparison. Three open-weight language models, Qwen3.8-27B^31^, Gemma 4 31B^32^, and GLM-4.7 32B^33^, annotated the same 27 manuscripts under the same schema using a single annotation prompt.

Experts largely agree on what they extract. Over all instances in which two human annotators both marked a field, 75.1% carried identical value strings, a further 1.9% were numerically equal after unit normalization and 9.9% differed only in wording (SapBERT^34^ cosine similarity ≥ 0.70), leaving 13.1% as genuine mismatches (Fig. 1a). Residual mismatches were lowest for technical fields and highest for biological and experimental design fields.

Yet when agreement is measured with pairwise F1, which counts every field marked by only one annotator as a disagreement^35–37^, it is moderate and variable. Scored on the extracted values, pairwise F1 under exact string identity ranges from 0.09 to 0.56 between individual annotators (mean of 0.36; Fig. 1b, lower triangle). Unlike Cohen’s kappa, F1 does not depend on the many slots that both annotators leave empty, and it is not deflated for fields that are stated in nearly every paper (kappa is reported for comparison in Supplementary Figure 1). The harmonized consensus and the independent full-corpus annotator both fall within this agreement range (mean of 0.48 and 0.38, respectively). We explored whether this gap between high conditional agreement and moderate F1 reflected (i) differences in wording or (ii) the decision to annotate. First, wording explains only a small part of the disagreement. Accounting for wording and units using SapBERT raises F1 in every pair (Fig. 1b, upper triangle), mostly in technical and biological fields but hardly in experimental design (Fig. 1c). Second, the largest discrepancy lies in the decision to annotate, which varies between annotators and between fields. The human annotators judge between 17 and 44% of slots (Fig. 1d), and those who annotate least show the lowest pairwise agreement (Fig. 1b). Across fields, conditional value agreement is above 80% for most fields whereas presence F1 ranges from 0.24 to 0.91 (Fig. 1e). Fields that papers state explicitly, such as organism, disease and cleavage agent, are recognized consistently. Genuine disagreement about the value itself is confined to a few fields with ambiguous definitions, such as factor value, separation and MS2 mass analyzer.

By contrast, the three models agree more with each other than the human annotators do on which fields are stated. Against human annotators, they reach a mean value F1 of only 0.22 at the lower end of the human range, but against each other 0.46 (Fig. 1b). The models also mark fields at similar rates (41% to 43% of slots), whereas human rates range from 17% to 44% (Fig. 1d). On presence, model pairs reach a significantly higher mean F1 than their human counterparts (0.82 vs 0.62, p = 0.023; Fig. 1f). Because random annotations also result in a non-zero F1, we compared each group with the F1 expected from random annotations at the same rate. Both lie well above this baseline (0.42 and 0.32, respectively), so the higher agreement is not caused by an increase in annotated fields. However, on values, model pairs are not significantly more consistent than human pairs (mean F1 0.57 vs 0.47, p = 0.37), although three model pairs give this test little power.

The models are therefore more internally consistent than the human annotators, but this does not mean they are more accurate. Indeed, models may share systematic biases that pairwise comparisons cannot reveal, just as agreement with a single human annotator does not establish correctness. What the comparison does show is that variability in manual annotation arises mainly from deciding whether a field is reported. An automated approach therefore needs explicit rules for when a field counts as stated, evidence for each value, and an explicit record when it is not.

### A grounded agentic framework for metadata extraction

The human annotation set out three main requirements for a reliable automated annotation approach: (i) it must be benchmarked against a human-annotated reference; and (ii) it must explicitly record evidence of presence and absence and (iii) to homogenize across datasets, values must be normalized to a controlled vocabulary. We designed an agentic text-mining framework to address both requirements. Within OPHELIA, agentic denotes the division of extraction over LLM agents, each with its own instructions. OPHELIA extracts experimental metadata directly from text. It reads a manuscript’s abstract, materials and methods and PRIDE project descriptor to output an SDRF-Proteomics file. As a paper typically contains information about the entire project and not always connected to the individual files, every row (raw file) of a dataset receives the same values. Other manuscript sections are deliberately excluded, since they introduce confusion whenever the text compares or situates itself against other studies or experiments.

Three specialized agents, covering biological, technical and experimental design metadata, handle this input under fixed prompts that provide definitions, extraction rules and explicit instructions. To limit unsupported extractions, three constraints apply: (i) model thinking is disabled during extraction; (ii) inference beyond what the text states is limited; and (iii) every extracted entity is paired with its supporting evidence for mechanical verification. Extracted entities are then normalized against 19 SDRF-Proteomics-supported ontologies (including CL^38^, UBERON^39^, NCBITaxon^40^, DOID^41^, PSI-MS^42^ and ChEBI^43^) using SapBERT^34^ embeddings and FAISS nearest-neighbor search^44^. Matching follows a hierarchy ranging from exact string matches to ontology-based semantic matches. This hierarchy determines how each extracted value is matched and accepted, but does not establish whether the value itself is correct. OPHELIA returns structured JSON across 38 metadata fields through DocETL^45^ (four of the 42 entity types evaluated in the human-annotation benchmark were excluded here for insufficient coverage in the training set). Fields may hold several scientifically distinct values, each with its own evidence, and values are restricted to the deposited experiment itself, excluding background or comparative context; missing information is recorded explicitly as unknown, and sample, replicate and fraction counts are never defaulted to one. A separate grounding check then verifies each value’s evidence against the source text, reconciling minor typographical differences and flagging evidence that cannot be located. Finally, a three-component quality-control layer checks ontology-supported consistency between biological fields, detects negated evidence with NegEx through negspacy^46^, and verifies numerical agreement between values and their cited evidence (Fig. 2). These checks do not automatically reject potentially incorrect values, but flag them for manual review. Flagged values are retained together with machine-readable diagnostics.

**Figure 2.**
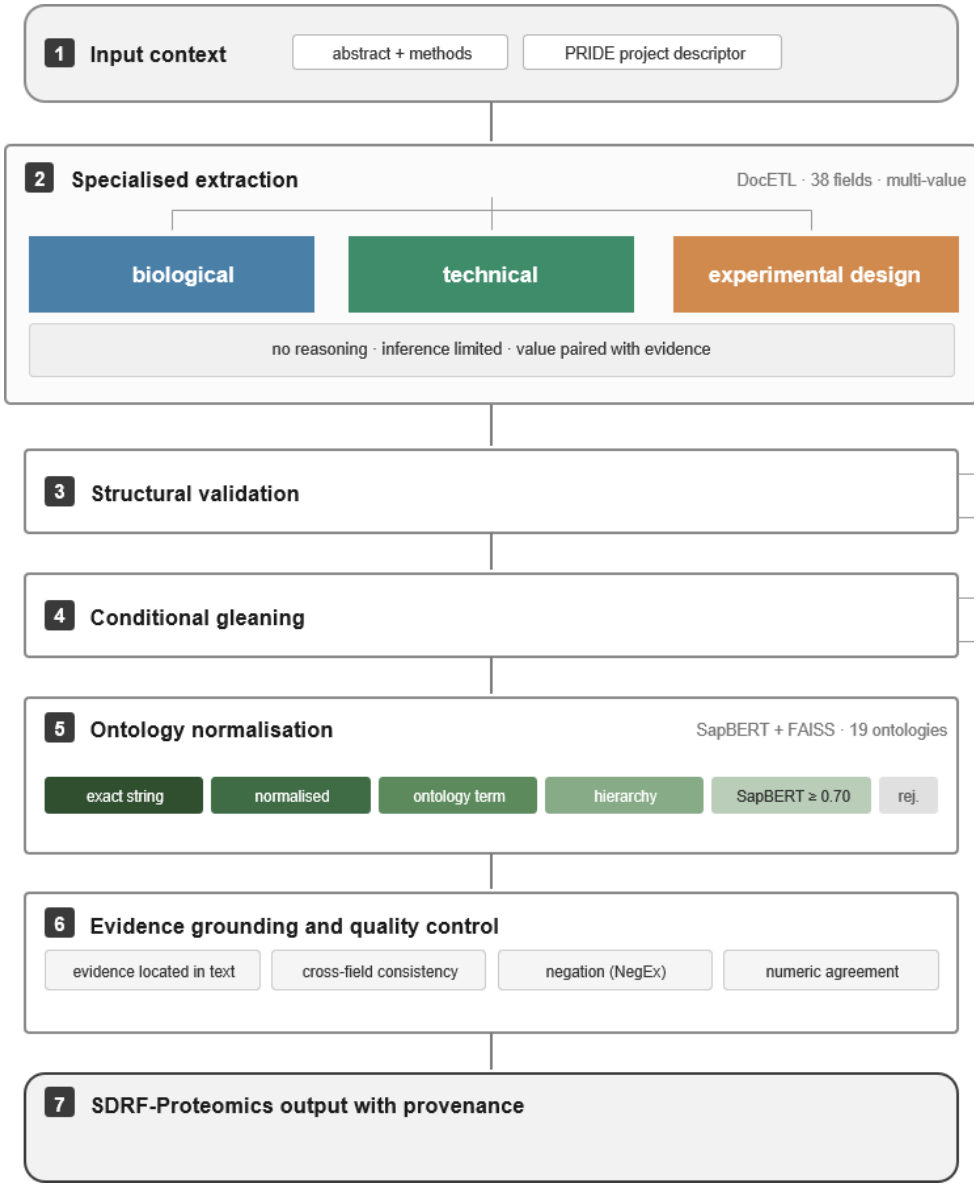
The OPHELIA agentic text-mining framework. Three specialist agents extract biological, technical and experimental design metadata across 38 fields from the manuscript abstract and methods section together with the PRIDE project descriptor, pairing every value with its supporting evidence span and recording absent information explicitly as unknown. Structural validation and conditional gleaning repair fields that are malformed or lack evidence, after which values are normalized against 19 SDRF-Proteomics-supported ontologies through a five-tier matcher. Evidence grounding and quality control flag values for review and retain them. The output is an SDRF-Proteomics file in which the project-level values are assigned to every deposited raw file, carrying for each value its evidence, ontology identifier, matching tier and quality-control flags.

### The framework determines performance, not the model

Using 137 PRIDE datasets with SDRF-Proteomics annotations, prompts were optimized on 107 training datasets and evaluated on 30 held-out test datasets. Extractions were scored against the SDRF-Proteomics reference annotations along three complementary axes: (i) weighted F1, which rewards a value for matching the annotation itself; (ii) Lin information content (Lin IC), an ontology-anchored metric which scores the semantic distance between the extracted and annotated ontology terms and so gives partial credit for a near-miss within the same branch; and (iii) a matching hierarchy decomposed into five categories.

To locate where OPHELIA earns its accuracy, we ran a cumulative ablation with three open-weight, locally deployable models (Qwen3.8-27B, Gemma 4 31B and GLM-4.7 32B), each repeated three times across six nested configurations: (i) a single master prompt producing bare extractions (S0); (ii) the same task split across three specialized agents (S1); (iii) the addition of field definitions, extraction rules, examples and an explicit unknown instruction (S2); (iv) structural validation with retries for unknowns (S3); (v) gleaning, a conditional pass that repairs fields that are malformed or lack evidence (S4); and (vi) ontology normalization (S5) (Fig. 3a). Once this structure was fixed, we separately benchmarked the complete OPHELIA pipeline across a wider set of open-weight and commercial models, to test whether the conclusion generalized.

**Figure 3.**
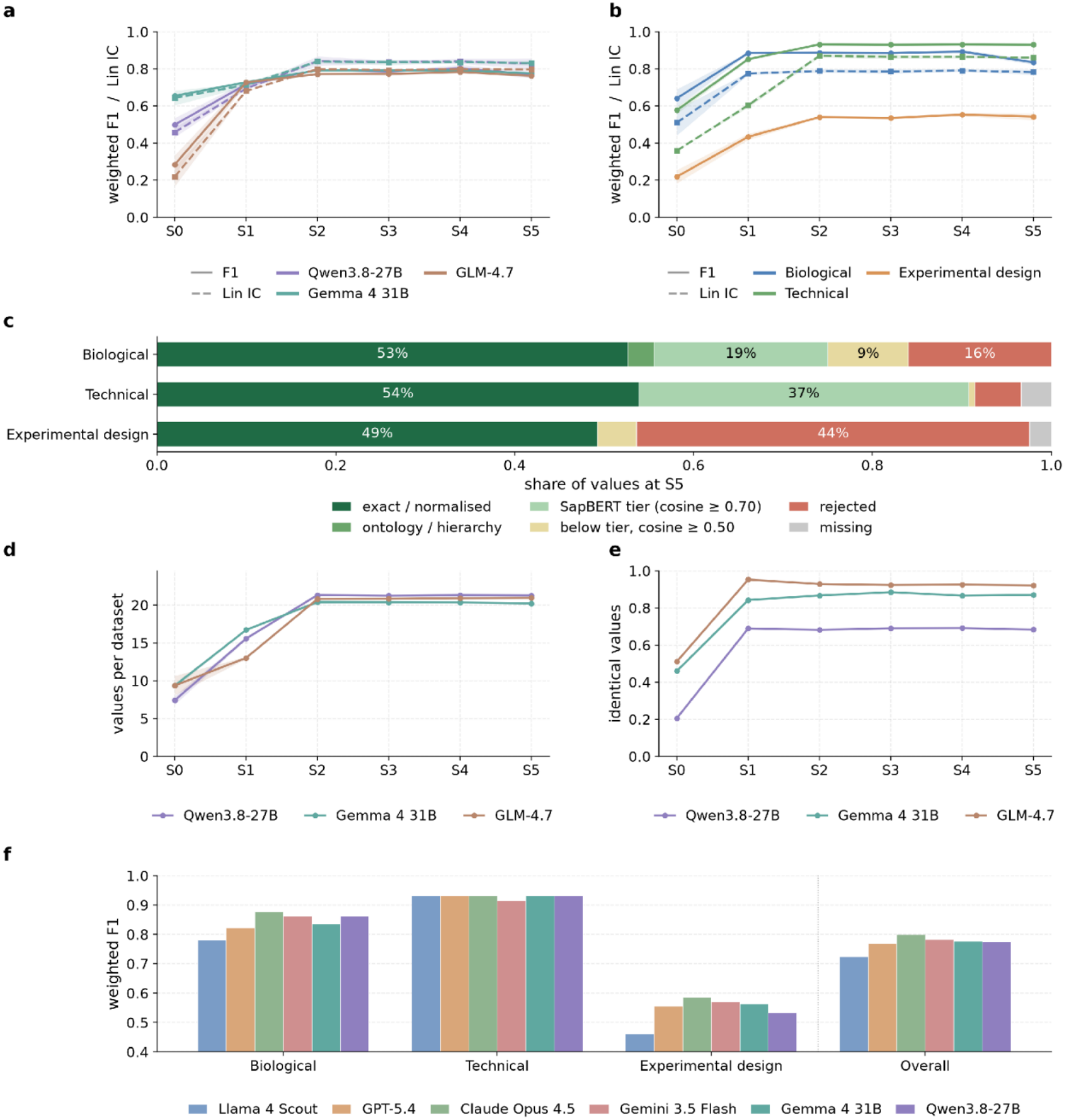
Cumulative ablation of OPHELIA on the 30-dataset test set. Arms: S0 single master prompt; S1 three specialized agents; S2 + field definitions, rules and examples; S3 + structural validation with retries; S4 + gleaning; S5 + ontology normalization. Three inference runs per arm at temperature 0 for Qwen3.8-27B, Gemma 4 31B and GLM-4.7 32B, scored against SDRF-derived reference with the five-tier matcher (numeric fields require equality). (a) Weighted F1 averaged over the three agents (solid) and mean Lin IC on the ontology-backed fields (dashed), per model; bands, ± SD over runs. (b) The same per agent, averaged over models; bands, ± SD over runs. Experimental design has no ontology-backed field and no Lin IC curve. (c) How the reference values are matched at S5, pooled over models and runs: exact or normalized string, ontology or hierarchy match, SapBERT cosine ≥ 0.70, accepted below that tier at cosine ≥ 0.50, rejected, or missing from the output. (d) Non-unknown values per dataset (mean ± SD over runs). (e) Share of dataset-field slots with identical values in all three runs. (f) Weighted F1 score of six open-weight and commercial models against reference on the same test set using the full OPHELIA pipeline.

At S0 the models diverge on both F1 and Lin IC. This divergence closes by S2, where all three converge onto a common plateau that holds flat throughout validation, gleaning and normalization (Fig. 3a). The increased performance from S0 to S1 is mainly influenced by an increased recall due to a drop in the number of *unknown* values being returned. Indeed, the single master prompt leaves between 35 and 80% of values unannotated, depending on the model (Supplementary Figure 2). The two subsequent ablation steps convert those silences into mostly correct values. Later stages add structure, validation and ontology-grounding, all essential for downstream usability, but they change neither extraction nor accuracy.

This convergence appears across all metadata categories (Fig. 3b) but experimental design settles lower. The acceptance tiers at S5 explain why this category-level gap persists (Fig. 3c), by decomposing F1 into how each reference value was accepted: exact string, ontology structure, semantic similarity or not at all. Biological and technical fields clear one of the accepted tiers for most reference values, leaving only a few outright rejections. Experimental design fields match exactly as often as the other two classes but most of the remaining annotations are rejected. This indicates that these values cannot be accepted at any tier, and that the rejections are not caused by different wording. The same acceptance pattern holds at the level of individual fields across the ablation arms (Supplementary Figure 3). At S5, per-field accuracy can be compared directly against the human-agreement ceiling established in Fig. 1, field by field, and, for ontology-backed fields, against how far a value that was not an exact match sits from the correct term.

OPHELIA impacts model behavior as much as accuracy. Under a single master prompt, the number of non-unknown values per dataset varies, both between models and between repeated runs of the same model. Once agents are specialized, output volume roughly doubles at S1 and converges across models at S2 (Fig. 3d). Three-run reproducibility rises at the same step but, in contrast to accuracy, does not converge across models (Fig. 3e).

Benchmarked across six models on the same 30-PXD test set, the open-weight Gemma 4 31B reached an overall F1 close to the strongest model in the comparison, Claude Opus 4.5, and level with Gemini 3.5 Flash and Qwen3.8-27B. Llama 4 Scout, by contrast, matched the top scorers on technical fields, trailed on biological fields, and fell furthest behind on experimental design, the gap that pulled down its overall score. Qwen3.8-27B reached the same plateau as Gemma 4 31B and GLM-4.7 32B from S2 onward (Fig. 3a) and was selected for large-scale processing, pairing competitive extraction performance with the cost advantage of local, open-weight deployment (Fig. 3a, f).

### OPHELIA annotations match manually curated SDRFs in textual support

The previous benchmark measures extraction performance against manually curated SDRF-Proteomics annotations. However, as established earlier, human annotators show a substantial amount of variability. This means that an OPHELIA extraction being different from the manual reference does not necessarily mean that it is incorrect, and vice versa. We therefore performed an additional evaluation to assess how well the annotations were grounded in the source text, independently of their agreement with the manual reference.

To this end, we used an LLM judge (Gemma 4 31B with G-Eval^47^) to evaluate every value in both the OPHELIA and manually curated annotations across the 137 benchmark datasets against the manuscript abstract and Materials and Methods section, using the same prompt. The judge was a different model from the one used for extraction (Qwen3.8-27B), avoiding evaluation of its own output. Indeed, LLMs are capable of recognizing output generated by themselves and present self-preference bias^48,49^. An important distinction between extracted and annotated values is that OPHELIA extracts metadata from manuscript text, whereas manual curators could additionally consult sample sheets, raw files and PRIDE metadata. The judge, however, only had access to the manuscript text. Its assessment therefore measures textual support rather than the overall correctness of an annotation. A value rated as not supported by text is not necessarily incorrect but cannot be grounded using solely the manuscript. Per-sample values that could not be verified from the text were excluded from all rates (see Methods).

Across all annotations, the judge rated a larger share of OPHELIA values as correct than manually curated values (81% vs 75%), with a smaller share rated as not supported by the text (Fig. 4a). This difference was consistent across datasets (Wilcoxon signed-rank test, p = 9 × 10⁻⁶) and remained when assessing solely the test set. Because the two sources differ in their annotation coverage, we next restricted the comparison to the dataset-field pairs shared by both. Here, the two approaches performed similarly overall (Fig. 4b). OPHELIA scored higher on biological fields, similarly on experimental design fields and lower on technical fields. The difference in technical annotations was mainly caused by a single field regarding post-translational modifications for which OPHELIA and SDRF use different output conventions (Supplementary Figure 4). Experimental design remained the least well-supported category for both approaches, consistent with previous observations.

**Figure 4.**
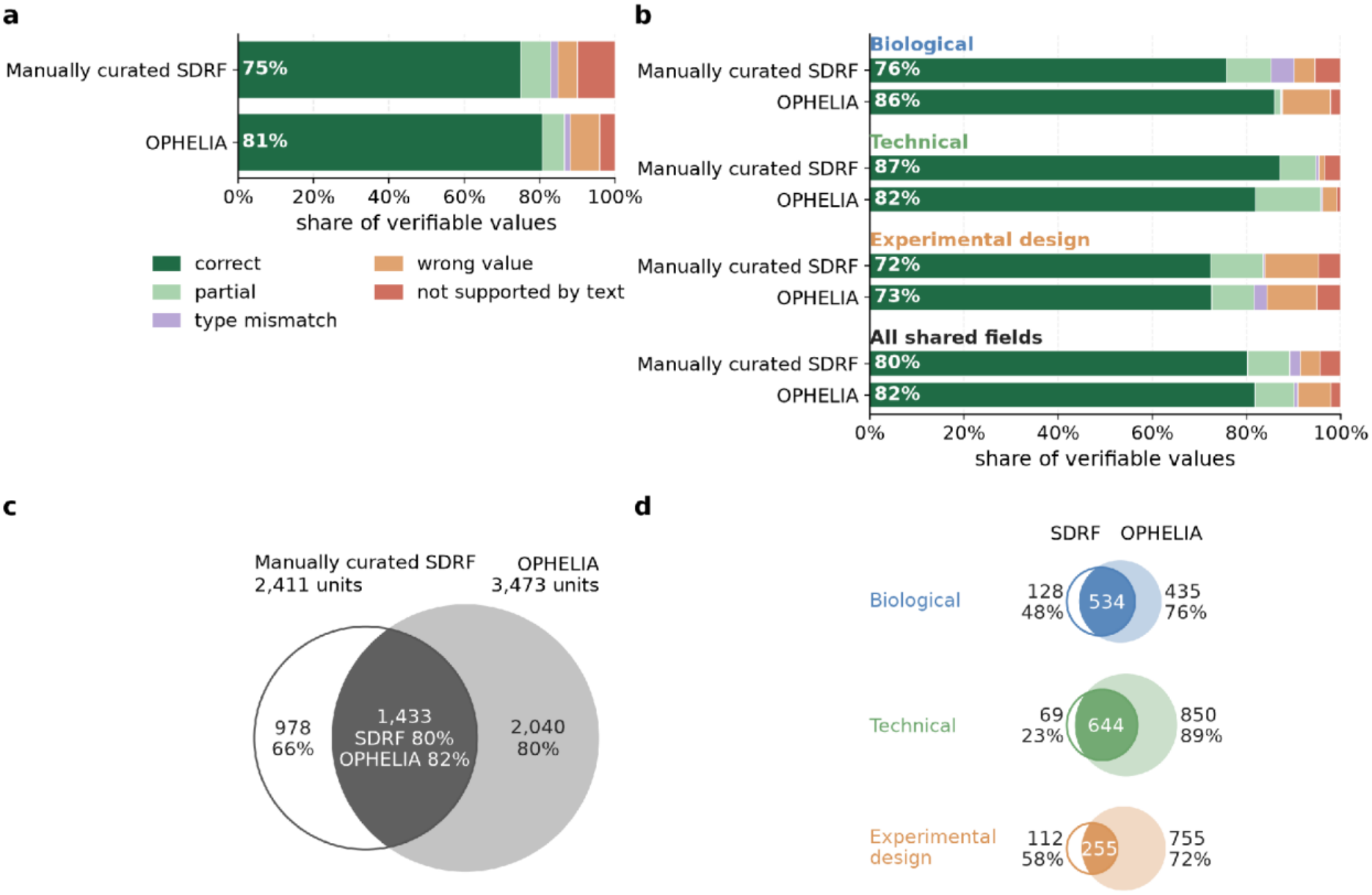
Judged against the manuscript text, OPHELIA’s annotations are as well supported as the manually curated SDRFs. 137 datasets (107 train, 30 test); OPHELIA’s extraction and the manually curated SDRF are both rated against the abstract and methods by an LLM judge (Gemma 4 31B) with the same prompt. The unit is a (dataset, field) pair; shares are of verifiable values (values labeled as not in text are excluded; see Methods). (a) Verdicts over all annotations each source made: manually curated SDRF, 2,411 units; OPHELIA, 3,473 units. (b) Verdicts over the 1,433 units both sources annotate, per agent category and over all fields. (c) Area-proportional Venn diagram of the units each source annotates: manually curated SDRF only (outline), both sources (dark) and OPHELIA only (light). Labels give the number of units and the share correct; for the shared units, the share correct of each source. Of the 978 units only in the manually curated SDRF, 669 are columns without a corresponding OPHELIA field (74% correct) and 309 are fields OPHELIA left empty (46% correct). (d) The same per agent category, one row each, drawn to one scale, with the manually curated SDRF on the left and OPHELIA on the right. The share correct of the shared units is given in (b).

When considering the textual support for values identified by only one source (Fig. 4c, d), OPHELIA recovered more entities with strong support. Manual curation yielded many additional entities not recovered by OPHELIA. These contained (i) 669 entities outside the scope of OPHELIA’s extraction prompt and (ii) 309 entities within the scope that OPHELIA failed to extract. The judge rated 74% of the former as correct, compared to 46% of the latter. Manual annotation allows more adaptation to the specific experimental design, a feature currently not supported within OPHELIA. However, where OPHELIA could have extracted a value but did not, fewer than half of the manually annotated values were supported by the manuscript. These mainly concerned per-sample replicate and donor information and technical details not explicitly reported in the text. These entities are not necessarily wrong but reflect the limited inference allowed by OPHELIA and its lack of additional sources of information such as supplements or file names. In contrast, when OPHELIA left a field empty, the manuscript was generally also silent, supporting the decision to record missing information as unknown rather than assigning assumed values (Fig. 2). The remaining discrepancies were concentrated in a few fields and largely reflected differences in their definitions (Supplementary Figure 4). Specifically, for factor value, OPHELIA reports the experimental variable rather than its value for each run; for PTM, it does not distinguish between fixed and variable modifications; and for age, it reports cohort-level rather than individual donor values.

### Dataset descriptors are essential to navigate the closed-access gap

We selected 1,736 human datasets from PRIDE and processed them with OPHELIA. Each dataset was annotated from three different sources: (i) manuscript text alone; (ii) PRIDE project descriptor alone; and (iii) both combined. The manuscript input consisted of abstract and, where accessible, also the methods section. This split the corpus into a closed-access group (abstract only, n = 1,135) and an open-access group (abstract plus methods, n = 601). This design allowed us to quantify what the deposited record adds to the published article, field by field, and how this contribution changes with access to the full manuscript.

Coverage followed a consistent, asymmetric pattern (Fig. 5a-c). For closed-access datasets, the descriptor alone populated two to three times as many fields and values as the abstract alone. For open-access manuscripts the balance shifted: manuscript text, now including the methods section, populated more than the descriptor alone, though the descriptor still recovered a handful of unique fields not present within the manuscript. On average the combined input populated more fields than either source alone in both groups, so manuscript and descriptor content are complementary, although individual datasets can lose fields because each condition is an independent extraction. The information contributed by each source also differed (Fig. 5d). In the closed-access group, the descriptor supplied most of the populated technical and experimental design fields, but a smaller share of biological fields. The deposited record therefore provides much of the technical annotation and a substantial part of the experimental design annotation, whereas biological information is largely shared between the two sources. In the open-access group, the descriptor’s contribution shrank, with most entities covered by both inputs.

**Figure 5.**
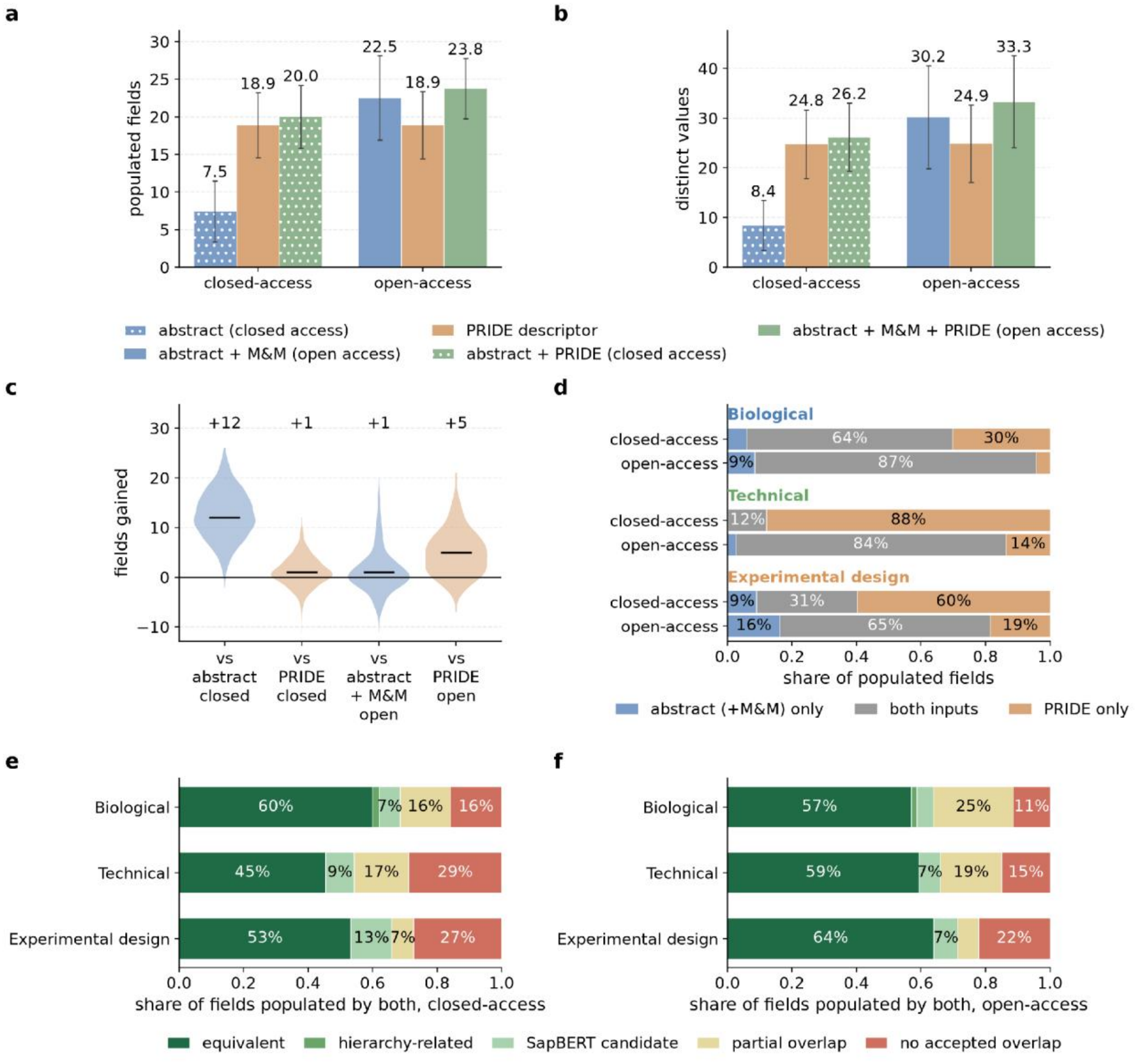
What the deposited PRIDE record adds to the article, across 1,736 datasets. Three extractions per dataset: manuscript text only (abstract, plus methods where available), PRIDE project descriptors only, and both combined; datasets split by whether a methods section could be extracted (closed-access: abstract only, n = 1,135; open-access: n = 601). (a, b) Populated fields and distinct values per dataset for each input (mean ± SD). (c) Per-dataset difference in populated fields between the combined input and each single input; numbers are medians. Negative values arise because each condition is an independent extraction. (d) Share of populated (field, dataset) slots per agent supplied by the manuscript run only, by both runs, or by the descriptor-augmented run only, for closed- and open-access datasets. (e, f) Fields populated by both runs, tiered by the five-tier matcher for closed-access (e) and open-access (f) datasets.

Coverage alone, however, does not establish whether the two sources agree on the values they report for the same field. Applying the five-tier matcher to shared fields showed that agreement was weakest for technical and experimental design entities, particularly in the closed-access group. Thus, even when the manuscript and descriptor originate from the same study, they can differ substantially in how individual experimental variables are reported. At the field level, this disagreement was concentrated in specific entities: integer counts agreed in the majority of cases, whereas contradictions occurred mainly in free-text and dataset-specific fields such as factor value, enrichment and ionization type (Supplementary Figure 5).

PRIDE descriptors therefore provide a fallback for closed-access papers, but only partially: (i) they mostly provide technical annotation; (ii) they provide some experimental design annotation when the full text is inaccessible, but the methods section, when available, describes the experimental design more comprehensively; and (iii) the two sources contradict each other most for technical and experimental design fields, especially when the article is closed access. The discrepancy between the two sources can be partly due to the fixed 5,000-word limit within PRIDE descriptors requiring data submitters to be more concise compared to the original publication.

## Discussion & conclusion

In this work, we introduce OPHELIA, a grounded agentic framework for extracting proteomics metadata from scientific literature. By constraining large language models (LLMs) within a framework of specialized agents, explicit field definitions and extraction rules, we substantially reduce performance differences between models, allowing open-weight models to perform comparably to commercial alternatives. This is consistent with recent observations in transcriptomics^28^. Importantly, this makes large-scale metadata recovery more financially feasible while providing control over model versions and their reproducibility. Indeed, model provenance is particularly important for a resource intended for long-term reuse: just as the origin of an extracted entity should be traceable, so should the model responsible for its extraction. OPHELIA therefore links every annotation to its supporting text and retains its normalization and quality-control history, providing a traceable foundation for downstream quality control and filtering. As automated and agentic metadata annotation becomes more common, the origin of these annotations (e.g., agent-generated or author-submitted) should remain distinguishable.

Our evaluation also highlights important limitations inherent to metadata annotation, independent of the entity performing it. Human experts showed substantial disagreement, making manually curated SDRF an imperfect reference for assessing correctness. Although LLMs agreed more consistently with one another, this does not necessarily indicate greater accuracy, as models may share systematic biases. An independent LLM judge provides a complementary source of validation by asking whether an extracted value, whether from a human or an LLM, is supported by the source text. This showed comparable performance between human annotators and OPHELIA. Fields OPHELIA left empty were generally also absent from the text. In contrast, fields OPHELIA failed to extract showed lower support by the LLM judge. This can be attributed to the additional sources available to the annotators such as file names and sample sheets, and to human inference, neither of which the judge could verify from the text alone.

Across the different evaluations, metadata concerning experimental design proved to be the most challenging throughout: showing the lowest agreement between human annotators, the lowest extraction performance and the weakest textual support. This can be attributed to incomplete or ambiguous description in the manuscript, often requiring interpretation or information from other sources such as supplementary files or raw file names. Human annotators can adapt their annotations to the specific experimental design, whereas OPHELIA currently applies a set extraction schema across all experiments. This one-size-fits-all approach results in high-level, trustworthy metadata but does not account for the fact that different experimental designs require different metadata categories to ensure reproducibility, such as in metaproteomics or single-cell proteomics. Future work will therefore involve introducing an agent that first identifies the type of experiment and subsequently adapts the metadata extraction following the templates outlined by the SDRF effort which are determined through community consensus.

Throughout our work, a general observation is the limited information available within the text. But what if even that text is unavailable to users due to closed-access manuscripts? We show that repository descriptors are a valuable fallback in this scenario. However, they contain proportionally more technical information and less detail on experimental design and can sometimes disagree with the associated manuscript. A more comprehensive approach would therefore rely less on the description of the data and more on the data itself. Indeed, technical properties, such as instrument configuration and acquisition parameters, can be recovered using tools such as RunAssessor^50^, MetaXtract^51^ or MARMoSET^52^. Tools that compare spectral similarity, such as compareMS2^53^, could group related samples such as fractions or replicates. Biological context will rely on information directly from the proteomes, such as markers indicating sex^54^ or contamination^55^, models for tissue classification^9^ or species through taxonomic inference^56^. Integrating these sources while retaining the provenance of each extracted value could enable more complete and independently verifiable metadata annotation.

Ultimately, retrospective extraction can recover only what has been reported or recorded. Neither language models nor raw-data analysis can reconstruct experimental details that were never documented or measured. OPHELIA provides a scalable and traceable means of recovering metadata from existing proteomics literature, but it cannot replace complete annotation at deposition. Ensuring that experimental metadata is recorded accurately when datasets are submitted remains the most effective way to make public proteomics data reusable.

## Materials and Methods

### Dataset identification and input preparation

OPHELIA processes proteomics datasets identified by their ProteomeXchange accession numbers (PXD identifiers). These identifiers were retained throughout input preparation, extraction and postprocessing to associate the generated metadata with the corresponding PRIDE projects.

The prepared corpus comprised 1,737 datasets. One dataset (PXD001017) was excluded from all analyses because its PRIDE-only extraction did not complete, leaving 1,736 datasets. Input text was assembled from abstract text, available materials and methods, PRIDE project properties, and available PRIDE sample- and data-processing protocols. The input-preparation script preferentially selected a PubMed abstract when available and otherwise used the abstract section supplied through PRIDE. The preparation manifest recorded 296 PubMed-sourced and 1,441 PRIDE-sourced abstracts. Extracted methods were available for 601 datasets; the remaining 1,136 datasets (1,135 after exclusion of PXD001017) lacked methods in the prepared input. This classification describes input availability and does not imply that the published article lacks methods.

Text was parsed using explicit section boundaries and assembled into separately labeled blocks. Introduction, results, supplementary text and pre-existing SDRF summaries were excluded from the prepared extraction input. PRIDE project properties included organism, organism part, disease, instrument, modification, experiment type, quantification and keyword descriptors where available. Sample- and data-processing protocols were each available for 1,727 datasets. Explicit missing-value markers were treated as unavailable text and were not included as substantive evidence.

A preparation manifest recorded the accession, input paths, abstract provenance, section availability and section lengths. For the source-comparison experiments, input hashes were additionally retained to verify that the intended source blocks were preserved.

### Agent-based metadata extraction

Extraction was implemented using DocETL and three specialized agents addressing biological characteristics, mass-spectrometry procedures and experimental design. Together, the agents targeted 38 predefined metadata fields. Biological fields described characteristics such as species, tissue, cell type, cell line and disease state. Technical fields described instrumentation, acquisition, sample preparation, labeling and modifications. Experimental design fields described study comparisons, experimental factors and sample, replicate and fraction counts.

Each agent used a fixed prompt specifying field definitions, extraction scope, evidence requirements and the expected output structure. Prompts instructed the model to extract information relevant to the deposited proteomics experiment and to exclude entities mentioned solely as background, biological motivation or descriptions of unrelated experiments. Inference was restricted to circumstances explicitly permitted by the field instructions; it was not treated as unrestricted completion of missing metadata.

The production multi-value format represented each field as a list of objects containing a value and its supporting evidence. Scientifically distinct values were represented separately, allowing heterogeneous datasets to retain multiple organisms, tissues, instruments or experimental conditions. Unsupported or unavailable information was represented as {“value”: “unknown”, “evidence”: “”}.

PRIDE properties were treated by the prompts as dataset-level descriptors. The prompts specified how these descriptors should populate the extraction schema and distinguished anatomical regions, biological cell populations, named cell lines and sample materials. Every extracted value was required to have its own evidence. For PRIDE property-derived values, the production prompt requested the complete corresponding property line.

### Model inference and execution

For the production runs and source-comparison experiments described here, Qwen3.8-27B was served locally through vLLM using the recorded model identifier Qwen/Qwen3.8-27B. Inference used the vLLM 0.27.1 container with model weights loaded in bfloat16 (BF16) precision without quantization. Each model server used one NVIDIA B300 GPU, a tensor-parallel size of one, a maximum sequence length of 65,536 tokens and a GPU-memory-utilization setting of 0.70. Model loading occupied approximately 51.1 GiB of GPU memory, excluding additional memory required for the key-value cache and runtime overhead.

The corpus of 1,737 projects was partitioned into eight chunks of 217-218 projects. Independent model servers processed the chunk, with biological, technical and experimental design extraction executed within each chunk. Production tasks were scheduled at staggered times, whereas the source-comparison experiments allocated eight GPUs concurrently. Production tasks reserved 32 CPU units and 256 GiB of host memory per server; the eight-worker source-comparison jobs reserved 96 CPU units and 2 TiB of host memory in total. These allocations describe the tested configurations and are not minimum hardware requirements. Model snapshots, extraction prompts and configuration files were retained for reproducibility. The manuscript-input and PRIDE-only conditions used copies of the same frozen production version of OPHELIA.

The standard DocETL request timeout was 600 seconds, with automatic timeout retries disabled at that level. Targeted repair runs used an existing configuration with a 1,800-second timeout. These settings governed execution and recovery; they were not used as criteria for accepting an extracted value.

The manuscript-plus-PRIDE production run consumed 4.20 allocated B300 GPU-hours, including targeted recovery jobs. The interval from the first task starting to the final recovery task completing was 5 h 14 min, including gaps between scheduled tasks. The completed run produced 5,211 raw and 5,211 normalized agent outputs across all 1,737 projects. In the five initially complete chunks with retained phase timings, server startup required 232-273 seconds and subsequent extraction, normalization and output auditing required 741-1,638 seconds per chunk.

For the manuscript-only control, the eight-GPU main job lasted 32 min 01 s. Nine missing agent records were subsequently recovered from cached model responses without additional inference in a CPU job lasting 2 min 15 s. Including the intervening scheduling gap, completion took 56 min 08 s. Reported runtimes exclude initial model downloads, ontology retrieval and index construction, input preparation and downstream benchmark scoring.

### Ontology normalization

Extracted values were normalized using field-specific ontology mappings. The configured resources comprised 19 ontologies or controlled vocabularies, including CL, CLO, UBERON, a curated NCBITaxon-derived species subset, DOID, Mondo, PSI-MS, UNIMOD, ChEBI, EFO and additional domain-specific resources.

Normalization first evaluated deterministic lexical matches within the requested ontology namespace. Unambiguous primary-label matches took precedence over synonym matches. Exact or explicitly curated synonyms could also support deterministic normalization. Ambiguous labels and related synonyms were distinguished from unambiguous equivalence and were not automatically assigned to a single concept.

Values requiring embedding-based resolution were represented using cambridgeltl/SapBERT-from-PubMedBERT-fulltext. Text was tokenized with a maximum length of 128 tokens, and the final-layer [CLS] representation was L2-normalized. FAISS indices supported nearest-neighbor retrieval against ontology labels and indexed synonyms. The configured retrieval size was five candidates, with a similarity threshold of 0.70.

Normalization retained the original extracted value alongside the ontology identifier, preferred label, similarity information and diagnostic metadata. Raw and normalized outputs were stored separately to preserve traceability and permit inspection of normalization decisions.

### Evidence grounding and quality control

Evidence quotations were checked against the prepared input text. Where possible, minor typographical differences were reconciled to the corresponding source span. Known values with missing evidence, or quotations that could not be grounded to the input, received explicit diagnostic flags. Inferred values were distinguished by an inferred: prefix followed by supporting source text.

Three complementary checks assessed potential inconsistencies. First, ontology-supported cross-field checks evaluated biological relationships, including consistency between cell lines and species and between cellular, disease and anatomical annotations. Second, a NegEx-based detector implemented through negspacy identified potentially negated evidence. Third, numerical checks compared extracted quantities with the values appearing in their evidence.

Diagnostic flags were retained with the annotations and were not used to delete flagged values automatically. They therefore identified records requiring review without treating every flagged extraction as demonstrably incorrect.

### Output auditing and recovery

Mandatory QC resources were checked before extraction. Production outputs were subsequently audited for expected dataset coverage, required schemas, evidence-grounding issues and preservation of multi-value entries during normalization. Runs with missing required outputs were not marked as complete.

When requests timed out, cached responses were inspected before new inference was attempted. Recoverable responses were associated with their original inputs and prompts using exact request-cache keys. Recovered responses underwent the same evidence processing, confidence assessment, normalization and QC as normally exported responses. Only missing output files were added; completed annotations were preserved.

### Expert annotation

Twenty-seven open-access manuscripts were annotated in brat by nine EuBIC-MS annotators: one expert covering all 27 papers and eight annotators covering overlapping batches, plus a curated consensus per paper. The three models annotated the same abstract-plus-methods text in the S0 single-prompt configuration (see Cumulative ablation). Of 68 raw entity labels, 42 were retained: tagged by the consensus in at least three papers and by at least two distinct annotators. Presence agreement was Cohen’s kappa on binary per-paper, per-label indicators over the papers a pair shared. Because most slots are empty, kappa was decomposed into raw agreement, chance agreement, the both-absent share and positive specific agreement (2·n11/(2·n11+n10+n01)); model-model against human-human differences were tested by an exact permutation over which raters are models (C(12,3) = 220 assignments). Value-level agreement used two schemes: exact string identity, and clusters of values within SapBERT cosine 0.70. Rarity was the share of papers in which the consensus stated the field; its relation to difficulty was tested by Spearman correlation over human pairs.

### Benchmark reference and matching

Prompts were developed on 107 datasets with manually curated SDRF-Proteomics files and evaluated on 30 held-out datasets. Reference values were derived per agent and field from the SDRF (12 datasets) or from curated annotation files in the same schema (18 datasets); taxon-identifier prefixes in organism values were stripped during conversion. Six fields not reported in the manuscript (material type, PTM, technology type, developmental stage, ethnicity, mass analyzer) were excluded, leaving 16 fields and 179 reference values per run.

Each extracted value was compared with its reference value by a five-tier matcher: exact string; normalized string (case and trademark symbols); identical ontology term; ancestor-descendant relation within four is_a edges in CL or UBERON; SapBERT cosine ≥ 0.70. Numeric fields (replicate, sample and fraction counts, collision energy) were compared as numbers and accepted only when equal, because SapBERT places unrelated small integers above the semantic threshold. Multi-valued fields were scored per reference value against the best extracted value, averaged. A reference value counted as a true positive when an extracted value was present and its match score reached 0.50, as a false negative when no value was extracted, and as both a false positive and a false negative when a value was present but did not match. Precision, recall and F1 were computed per agent and the overall F1 is the mean over the three agents. For the ontology-backed fields (species, tissue, cell type, cell line, disease, instrument, cleavage agent, label) agreement was additionally graded by Lin IC, 2·IC(MICA)/(IC(a)+IC(b)) with IC(c) = −log2((|descendants(c)|+1)/(N+1)), on the is_a (plus part_of for anatomy) graph of the relevant ontology, after resolving both values with the normalizer; cell types and cell lines were resolved against both CL and CLO. A missing or unresolvable extracted value scored 0; reference values that did not resolve were left out of the denominator.

### Cumulative ablation

Six arms were run on the 30 test datasets with frozen prompts: S0, one master prompt returning bare extractions; S1, three specialized agents; S2, S1 plus field definitions, rules, examples and explicit unknown handling; S3, S2 plus structural validation with retries; S4, S3 plus gleaning; S5, S4 plus ontology normalization. Inputs were restricted to title, abstract and methods. Each arm was run three times per model at temperature 0; figures report the mean and standard deviation over runs. Output volume is the number of non-unknown values per dataset; unanimity is the share of (dataset, field) slots whose normalized value was identical in all three runs. The composition of accepted values at S5 records which matcher level accepted each reference value. A value of ‘unknown’ returned after normalization is counted as an attempted value, which slightly lowers precision at S5.

### Comparison of input sources

The contribution of different input components was evaluated using three conditions: abstract plus available methods; PRIDE project properties and available processing protocols alone; and both components combined. Source-specific inputs were generated by retaining or removing complete labeled blocks from the same prepared documents. The abstract-plus-methods condition contained no PRIDE property or protocol blocks, although its abstract text could originate from PRIDE as described above.

Coverage was measured as the number of populated metadata fields and the number of distinct values within fields per dataset. Unknown values were excluded. Multiple values within a field increased the distinct-value count but contributed only one populated field. Means were calculated separately for datasets with and without methods. Combined-input outputs were treated as independent extractions, not as the calculated union of the source-specific outputs.

For the abstract-plus-methods versus combined-input comparison, field overlap distinguished shared populated fields from fields populated in only one condition. Within shared fields, values were compared using one-to-one matching. Lexical, numeric and unambiguous ontology equivalence were distinguished from broader-narrower ontology relationships and SapBERT semantic candidates. Hierarchical comparisons traversed up to four is_a edges; semantic candidates required cosine similarity of at least 0.70. Partial overlap and absence of accepted overlap were reported separately. Neither extraction was treated as reference, and coverage or agreement was not interpreted as an accuracy estimate.

The three extractions were made with the frozen production version of OPHELIA, and coverage is reported separately for the closed-access (1,135) and open-access (601) datasets. In addition to the tiers above, the fields populated in both the manuscript-only and the combined run were graded with Lin IC on the ontology-backed fields (see Benchmark reference and matching), and the experimental design fields with a field-appropriate rule: Lin IC on EFO for technology type and on EFO, Mondo, UBERON, CL and ChEBI for factor values; identity for the nine-value experimental design vocabulary; and, for counts, equal (agree), within one (partial) or otherwise (disagree). The conditions are independent stochastic generations, so that a dataset can lose fields when PRIDE text is added. Field counts include schema aliases.

### LLM-as-a-judge evaluation

Most public proteomics datasets have no reference annotation and there are too many to check manually. We therefore built an automated judge that assesses annotation quality. The judge takes two inputs: an SDRF-Proteomics file, produced either by the framework or by manual curation, and the text from which it was derived. For each annotated value it decides whether the value is correct and complete and supported by the given text. The judge was implemented in Python on the G-Eval^47^ metric of DeepEval^57^. The evaluation criteria and the order of evaluation steps were given to the judge model in a fixed system prompt and the model wrote out a full assessment for each annotated value.

Each request contained the manuscript text, declared as the source of truth and a structured description of values. The description gave the definition of the field and the extracted values as written in SDRF for that field. The prompt asked the judge to answer four questions in a fixed order: whether the value belongs to the field, whether its content is stated in the text, whether it describes the proteomics experiment rather than another experiment and whether it follows the format of the field. The judge then rated the value as high, medium or low. High denoted a correct and complete value. Medium denoted a value which was incomplete or contained a small mistake that the text allows to be fixed, such as wrong format, missing required part, a less specific or related term than the one the text states (for example, Q Exactive when the text states Q Exactive Plus) or a wrong detail. In that case the judge also gave a corrected value. Low denoted a value that belongs to another field, is not stated in the text or is stated but describes something else. These ratings were converted into five verdicts. A high rating became correct and a medium rating became partial. A low-rated value was classified as type mismatch when it belonged to another field, as not supported by text when it was not found in the text,and as wrong value otherwise.

The judge model (Gemma 4 31B, served through OpenRouter) was run with thinking enabled, at temperature 0. Requests that returned empty or repetitive output or output without a verdict were repeated up to three times. Temporary server errors were retried. Values still without an answer were retried in two further rounds. The prompt and rules were developed on the training datasets by reviewing the judge’s reasoning in cases of disagreement or doubt. The full prompt, field definitions and rules are available in the code repository (see Code availability).

The 137 benchmark datasets (107 training, 30 test) were judged for two annotations: the raw extractions of OPHELIA before ontology normalization, converted to SDRF, and the manually curated SDRF files. The judge (Gemma 4 31B served through OpenRouter, DeepEval G-Eval) read the same abstract and methods text that OPHELIA used, and applied one prompt to both sources. Model thinking, which was disabled during extraction, was enabled for the judge. One judgment was made per distinct value of a column; run-level columns (replicates, fraction, individual and factor value) were judged as a single run-to-value mapping. Each value received one verdict: correct, partial, type mismatch, wrong value or not supported by text. After judging, a fixed rule relabeled a value as not in text when it is probably per-sample information from a source the judge does not see: a value not supported by text in a sample or subject column that holds at least five distinct values or both sexes; donor sex, ancestry, age or developmental stage on rows that name a cell line; and an age or body mass index (BMI) within a range printed in the manuscript (an age or BMI outside every printed range was relabeled as wrong value). The rule was never applied to technical or run-level columns. It relabeled 1,003 manually curated SDRF values and 1 OPHELIA value, which were retained in the annotation but excluded from all rates. Without the rule the manually curated SDRF would score lower: counting the relabeled values as not supported by text gives 71% correct and 14% not supported by text, against 75% and 10% with the rule, and counting all relabeled ages and BMIs as correct instead gives 73% and 13%. The unit of analysis is a (dataset, field) pair, with SDRF column names mapped onto the 38 schema fields; all other columns were treated as outside the OPHELIA schema. For each unit the share of verifiable values per verdict was computed, and reported shares are means over units. Counts were taken from the per-value review table, so that type mismatches are counted once. OPHELIA and the manually curated SDRF were compared per dataset with a Wilcoxon signed-rank test. Normalized extractions were judged separately: normalization changed 225 judged values and lowered the share of values rated correct, pooled over individual values rather than averaged over units, from 76.9% to 76.4% (test) and from 77.3% to 76.3% (training). Two judge sessions on identical input disagreed on 4.9% of 3,724 values, in both directions, and the pooled share correct moved from 77.0% to 77.1%.

## Funding acknowledgment

T.C., F.M.S., T.V.D.B., and W.B. acknowledge funding from the Research Foundation Flanders (FWO) [12A8W25N, 1286824N, G087625N, W000924N]. L.M. acknowledges funding from the Horizon Europe Project COMBINE [101191739] and the CHIST-ERA project ODEEP-EU [G0GDV23N]. This work was supported by the National Science Foundation - National Synthesis Center for Emergence in the Molecular and Cellular Sciences under Grant NSF MCB-2335029.

## Author contribution

T.C. conceived and supervised the study, and T.C. wrote the manuscript. H.R. led software implementation, with additional contributions from A.J. and S.H. I.S. supported pipeline development, contributed to metadata schema structuring, annotated the full benchmark corpus as the single expert, curated additional reference annotation files and manually checked extraction errors. F.M.S. developed and validated the LLM-as-a-judge evaluation and annotated data. J.U., K.K., M.L.P., M.P., M.W., S.d.l.C.F., T.C. and T.V.D.B. performed manual expert annotation for the human-annotation benchmark at the 2025 EuBIC-MS developers’ meeting. K.N. annotated in the cycles that established the annotation rules before the meeting and contributed to the design of the annotation protocol and to the framing of the human-model comparison. A.M., A.S., J.U., L.L., N.T., T.S. and V.S. contributed to the exploratory work at the same meeting from which this study arose, including metadata extraction from raw files and PDFs and early agentic and prompting approaches. E.W.D., S.W. and I.F. contributed to discussion within the NCEMS working group. L.M. & W.B. acquired funding and provided resources for the study. All authors reviewed and approved the final manuscript.

## Code availability

The OPHELIA source code, including the extraction prompts and the LLM-judge prompt, field definitions and rules, is available at https://github.com/CompOmics/textmining

## Supplementary figures

**Supplementary Figure 1.**
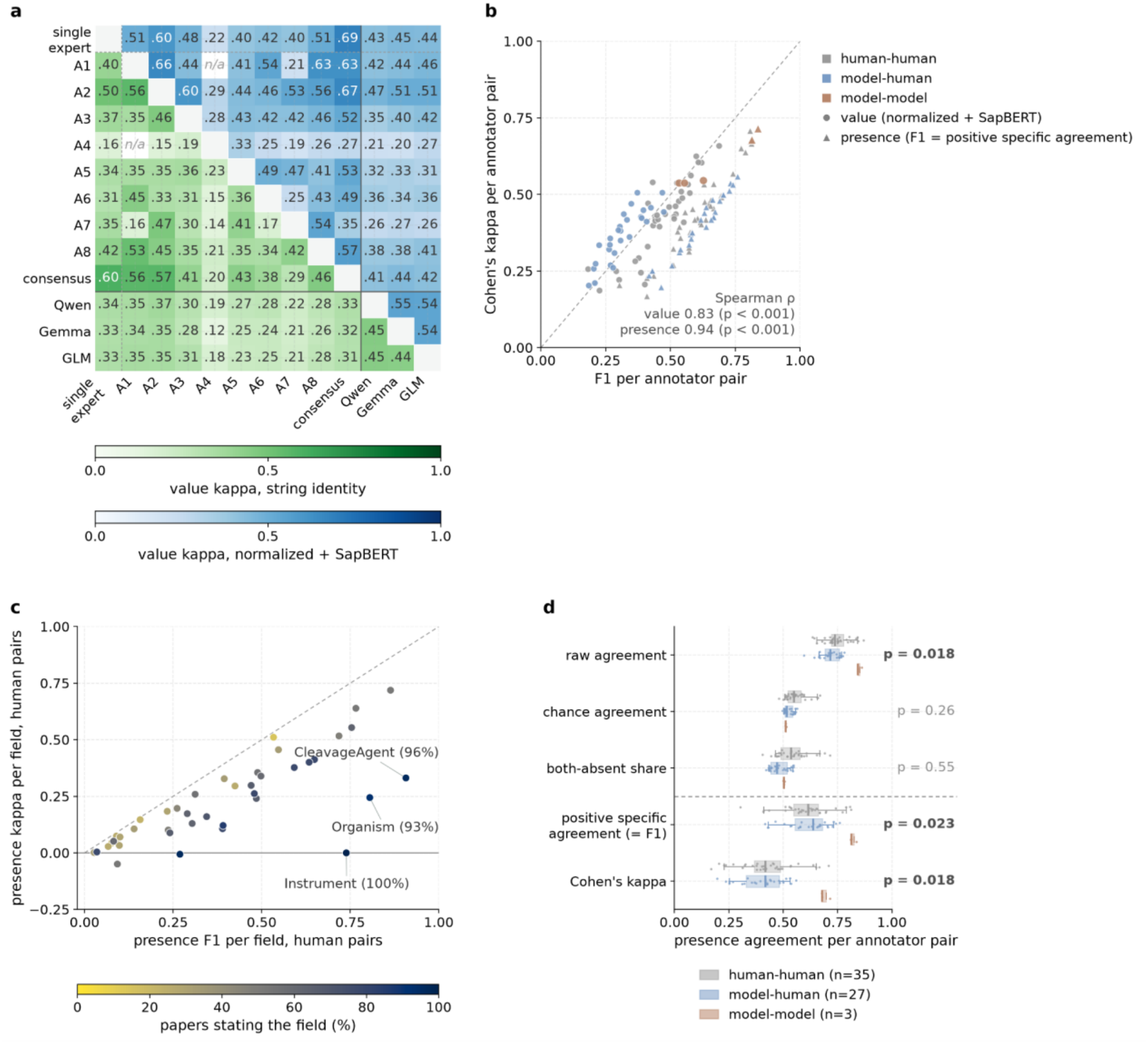
Cohen’s kappa ranks annotator pairs like F1 but is deflated by shared absence. (a) Pairwise value-level Cohen’s kappa for every pair of annotators and models, laid out as in Fig. 1b. Lower triangle, exact string identity; upper triangle, unit normalization and SapBERT-based matching; n/a, no shared papers. (b) Kappa against F1 per annotator pair for value agreement (circles; unit normalization and SapBERT-based matching) and presence agreement (triangles; presence F1 equals positive specific agreement), colored by pair group; the consensus is excluded. Dashed line, identity. Both metrics rank pairs similarly (Spearman ρ = 0.83 for value and 0.94 for presence; p < 0.001). (c) Presence kappa against presence F1 per field, averaged over human pairs and colored by the share of papers in which the consensus states the field. Fields stated in nearly every paper reach high F1 but kappa close to zero, because the chance correction of kappa is large when a field is almost always present. (d) Presence agreement per pair group (human–human, n = 35; model–human, n = 27; model–model, n = 3): raw agreement, chance agreement and the share of slots left empty by both raters (shares of all paper × field slots; above the dashed line), positive specific agreement (share of slots marked by at least one rater; equal to presence F1) and presence kappa. About half of all slots are left empty by both raters. p values, exact rater-level permutation test of model–model against human–human.

**Supplementary Figure 2.**
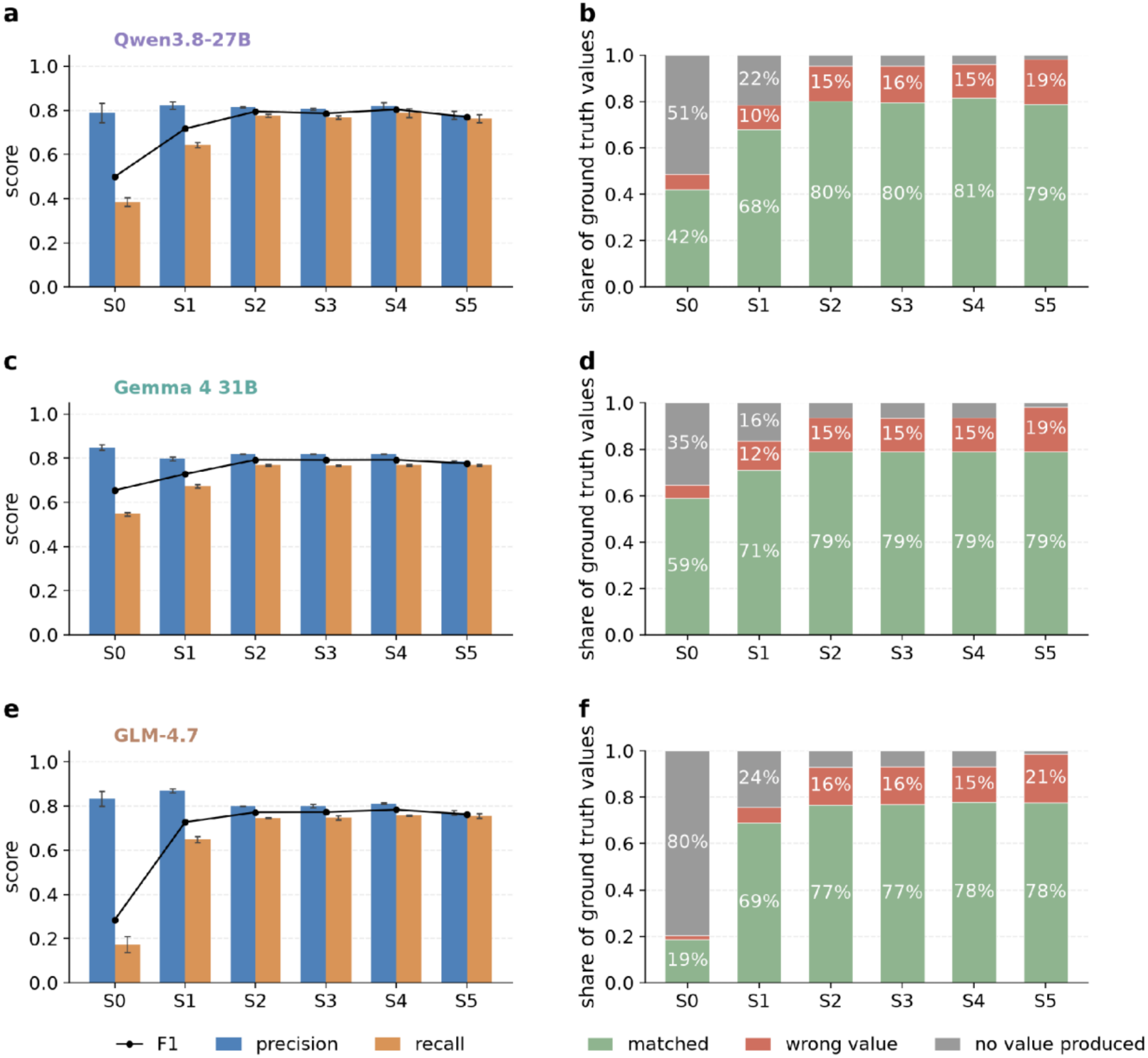
The cumulative ablation gains accuracy by answering previously unanswered fields. Per model (rows: Qwen3.8-27B, Gemma 4 31B, GLM-4.7 32B), on the 30 held-out datasets with 179 reference values, three runs per arm. Left (a, c, e): precision and recall per arm, mean ± SD over runs, with the mean F1 (line). Right (b, d, f): outcome of every reference value per arm, matched by the five-tier matcher (score ≥ 0.50), a value produced that did not match, or no value produced. Precision stays within 0.77-0.87 across the whole staircase while recall rises from 0.17-0.55 at S0 to ∼0.76 at S5, and the share of values left unanswered falls from 35-80% to 2%.

**Supplementary Figure 3.**
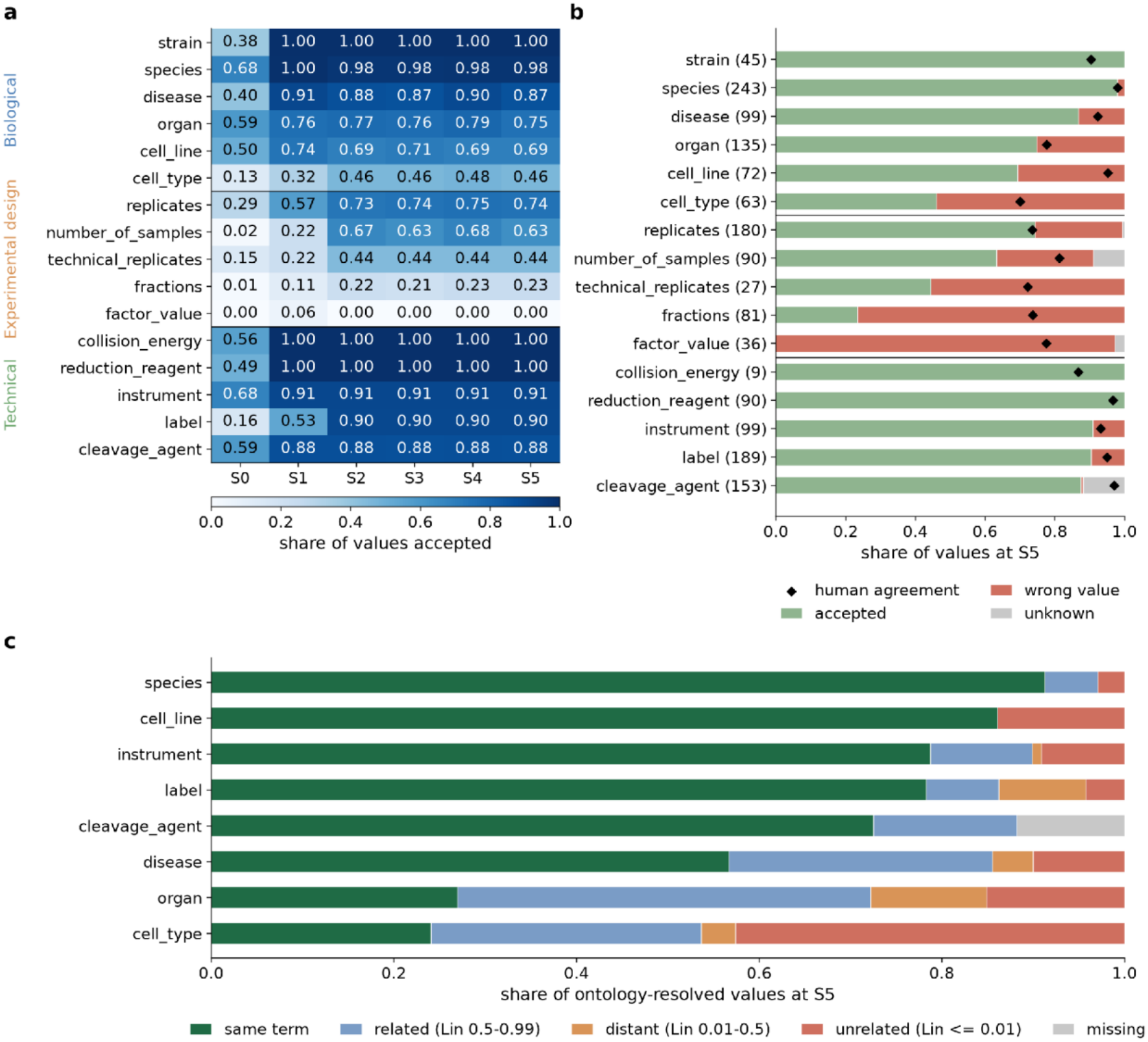
Per-entity acceptance, outcome and error distance along the cumulative ablation (Qwen3.8-27B, 30 test datasets). (a) Share of reference values accepted by the five-tier matcher per field and arm S0-S5, grouped by agent (biological, experimental design, technical). (b) Outcome per field at S5 (same rows as a): accepted, wrong value, or unknown; numbers in parentheses are reference values; diamonds mark the share of values on which human annotators agreed for the corresponding field (Fig. 1). (c) For ontology-backed fields, how far accepted or rejected values are from the reference term at S5: identical term, related (Lin 0.5-0.99), distant (Lin 0.01-0.5), unrelated (Lin ≤ 0.01), or missing.

**Supplementary Figure 4.**
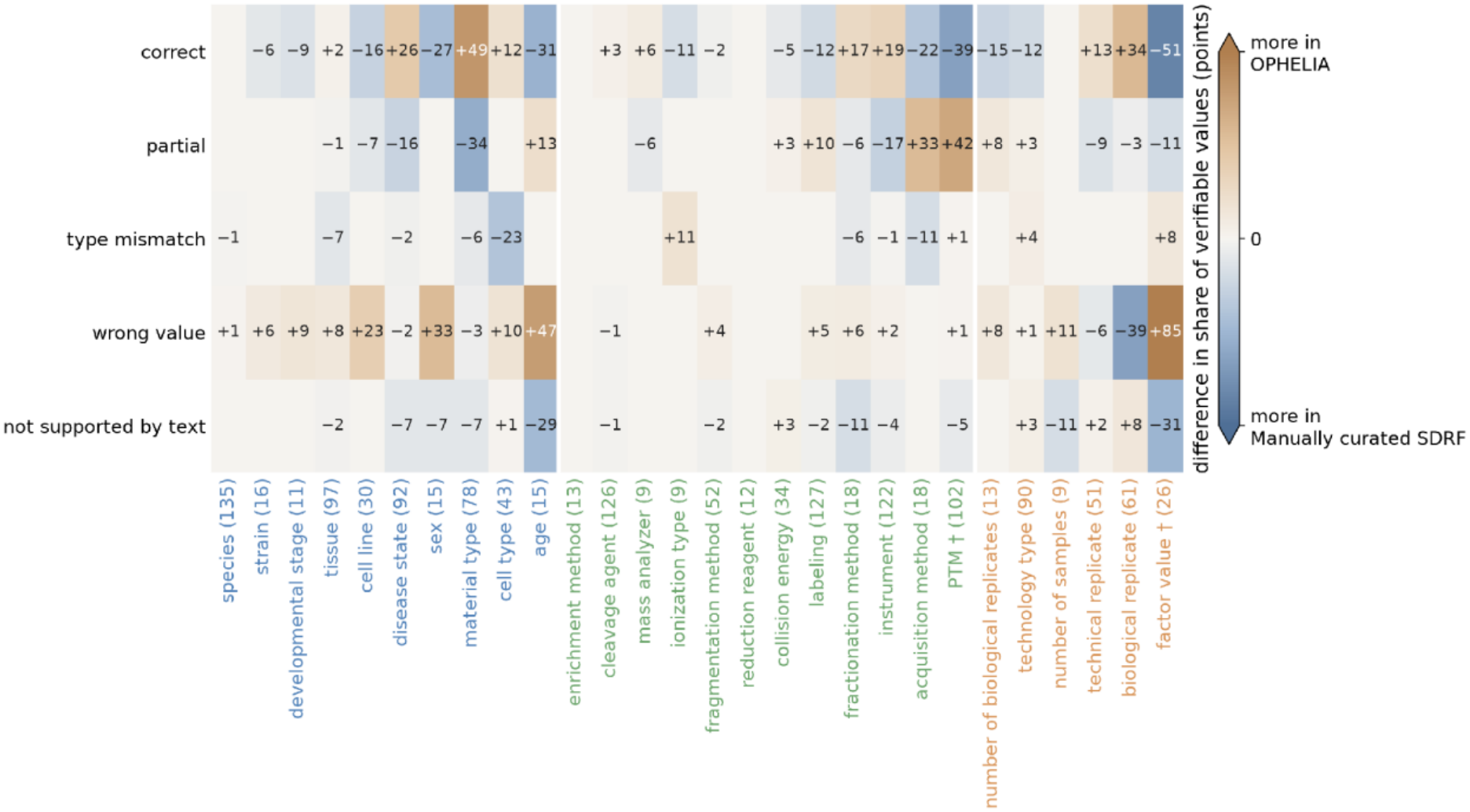
Verdict differences per entity. OPHELIA’s share of each verdict minus the manually curated SDRF’s, in percentage points, over the units both sources annotate. Orange: more often in OPHELIA; blue: more often in the manually curated SDRF; color capped at ±60 points, numbers exact. Columns are the 28 entities both sources annotate in at least 8 datasets, grouped by agent and ordered by mean share correct; (n) is the number of datasets. † marks a difference in format or definition: PTM (fixed or variable status) and factor value (variable name versus level per run).

**Supplementary Figure 5.**
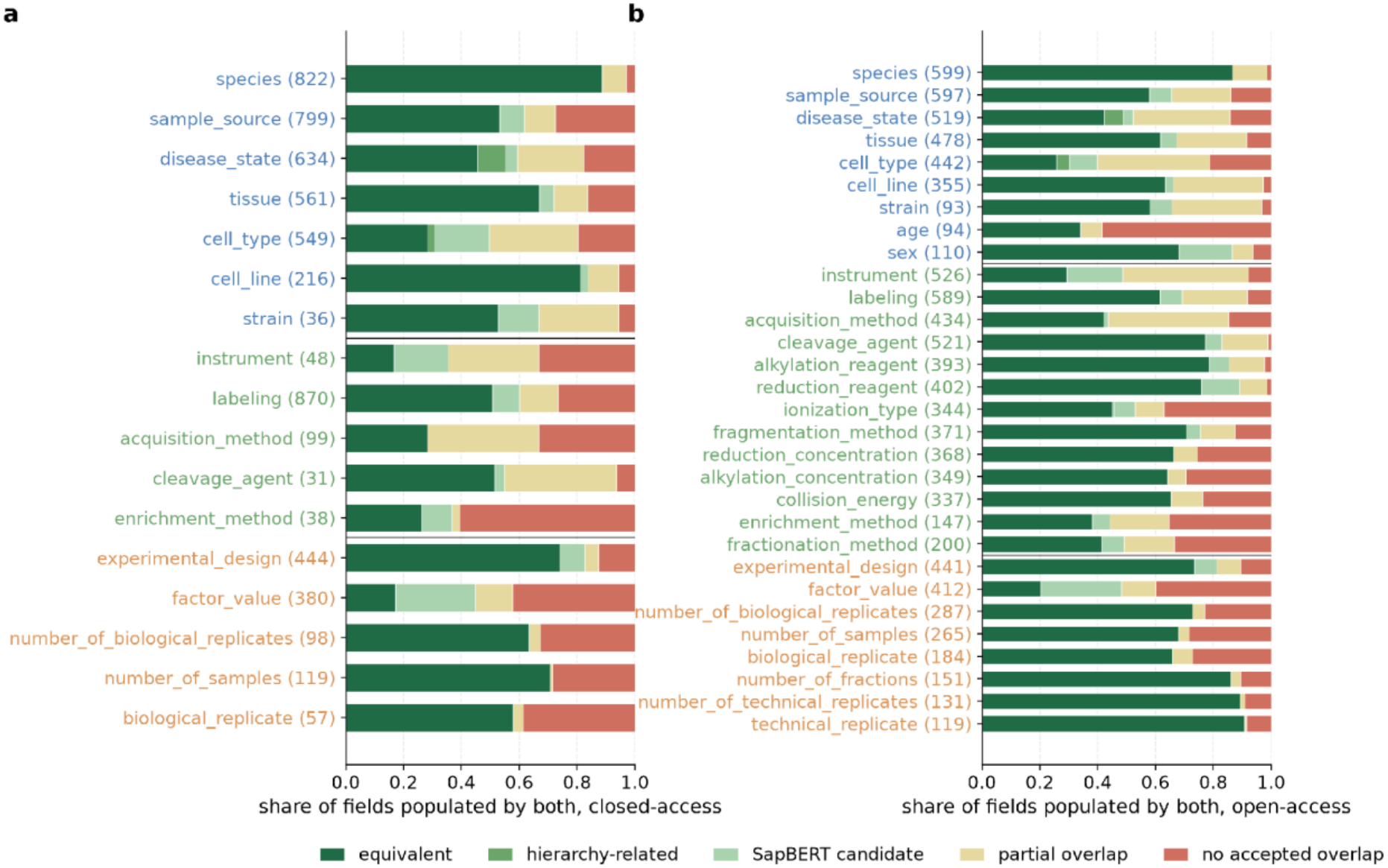
Agreement between the manuscript and the PRIDE descriptor per field. For each field populated by both the manuscript-only run and the descriptor-augmented run, the share of field-dataset pairs in each matcher tier, equivalent value sets, hierarchically related, SapBERT candidate (cosine ≥ 0.70), partial overlap, or no accepted overlap, for closed-access (a; abstract only, 1,135 datasets) and open-access (b; abstract plus methods, 601 datasets) datasets. Numbers in parentheses are field-dataset pairs.

## Notes

### Competing Interest Statement

The authors have declared no competing interest.

